# Dynamic interaction topology shapes transporter selectivity of urate-lowering agents

**DOI:** 10.64898/2026.11.27.769805

**Authors:** Yu Jiang, Wenzhuo Li, Xiaoqian Jing, Danming Liu, Sijin Wu, Dehua Yang

**Affiliations:** The National Center for Drug Screening, Shanghai Institute of Materia Medica, Chinese Academy of Sciences, Shanghai 201203, China; Department of General Surgery, Ruijin Hospital, Shanghai Jiao Tong University School of Medicine, Shanghai, China; School of Pharmacy, Fudan University, Shanghai 201203, China; Wisdom Lake Academy of Pharmacy, Xi’an Jiaotong-Liverpool University, Suzhou 215123, China

**Author notes:** These authors contributed equally to this work (Yu Jiang, Wenzhuo Li, Xiaoqian Jing).

**Keywords:** Urate-lowering agents, transporter selectivity, molecular dynamics

## Abstract

Against a rising global burden of gout, impaired urate excretion remains the dominant pathophysiological abnormality, making selective inhibition of urate transporter 1 (URAT1)-mediated reabsorption, while preserving urate elimination and drug disposition, a central therapeutic goal. Established urate-lowering agents such as benzbromarone and febuxostat show broad or off-target transporter inhibition, whereas selective URAT1 inhibitors dotinurad and recently approved ruzinurad, achieve clinical urate-lowering efficacy. The molecular basis of these divergent transporter profiles remains unresolved. Here, we compared dotinurad, ruzinurad, benzbromarone, and febuxostat across URAT1, ATP-binding cassette subfamily G member 2 (ABCG2), and organic anion transporter 1 (OAT1) using a unified structural and molecular dynamics framework. In URAT1, dotinurad maintained a distributed aromatic-polar network overlapping the urate-recognition region, and ruzinurad formed an R477-centered carboxylate anchor; benzbromarone adopted offset or extended poses with partial substrate-site overlap. In ABCG2, benzbromarone and febuxostat sustained interprotomer engagement; ruzinurad favored junction-centered aromatic confinement with exchangeable contacts, dotinurad exhibited localized, asymmetric recognition, supporting a transporter-selective profile favoring URAT1 inhibition while limiting interference with ABCG2-mediated urate efflux. In OAT1, febuxostat maintained an R466-centered carboxylate anchor, ruzinurad redistributed its carboxylate interaction between K382 and R466, and dotinurad underwent adaptive repositioning without persistent salt-bridge anchoring. These comparisons link transporter selectivity to dynamic interaction topology-the organization and persistence of aromatic and polar contacts. The resulting model associates selective URAT1 inhibition with coordinated, persistent on-target recognition coupled to more localized or adaptive off-target accommodation, providing a structural framework for prioritizing uricosuric agents that minimize interference with urate elimination and drug disposition.

**Highlights:**

- URAT1 recognizes dotinurad, ruzinurad, and benzbromarone by distinct modes.
- Dotinurad adopts compact URAT1 binding; ruzinurad anchors through R477.
- Benzbromarone adapts within URAT1 while retaining aromatic cavity contacts.
- ABCG2 binds benzbromarone/febuxostat stably but dotinurad/ruzinurad dynamically.
- OAT1 divides into persistent and adaptive ligand-binding modes.

## 1. Introduction

Hyperuricemia, defined as sustained elevation of circulating urate, is the biochemical prerequisite for monosodium urate crystal deposition and gout. Urate homeostasis reflects the balance between urate production and coordinated renal and intestinal elimination, with impaired excretion representing the dominant pathophysiological abnormality in most patients. Persistent hyperuricemia promotes recurrent inflammatory flares, tophaceous deposition, chronic erosive arthropathy, and nephrolithiasis, and frequently coexists with chronic kidney disease and cardiometabolic disorders. The GBD 2021 Gout Collaborators estimated that 55.8 million people worldwide were living with gout in 2020 and projected a 72.6% increase to 95.8 million prevalent cases by 2050, underscoring the increasing need for effective and selective urate-lowering strategies^1–3^. Urate excretion is coordinated by a polarized transporter network in the renal proximal tubule and intestine (**Fig. 1A**). Urate transporter 1 (URAT1; SLC22A12), located at the apical membrane, exchanges luminal urate for intracellular organic anions and constitutes the principal pharmacological target of uricosuric agents **(Fig. 1A)**^4^. In the secretory pathway, organic anion transporter 1 (OAT1; SLC22A6) contributes to basolateral uptake of urate and diverse organic anions, including many drugs, into tubular epithelial cells, whereas ATP-binding cassette subfamily G member 2 (ABCG2; BCRP) mediates renal apical and intestinal urate efflux **(Fig. 1A)**.^5,6^ Genetic or functional impairment of ABCG2 reduces extra-renal urate elimination and increases gout susceptibility. These opposing transport processes create an important pharmacological requirement: an effective uricosuric should strongly inhibit URAT1-mediated urate reabsorption while minimizing interference with the transporters that support urate elimination and drug disposition.

**Figure 1.**
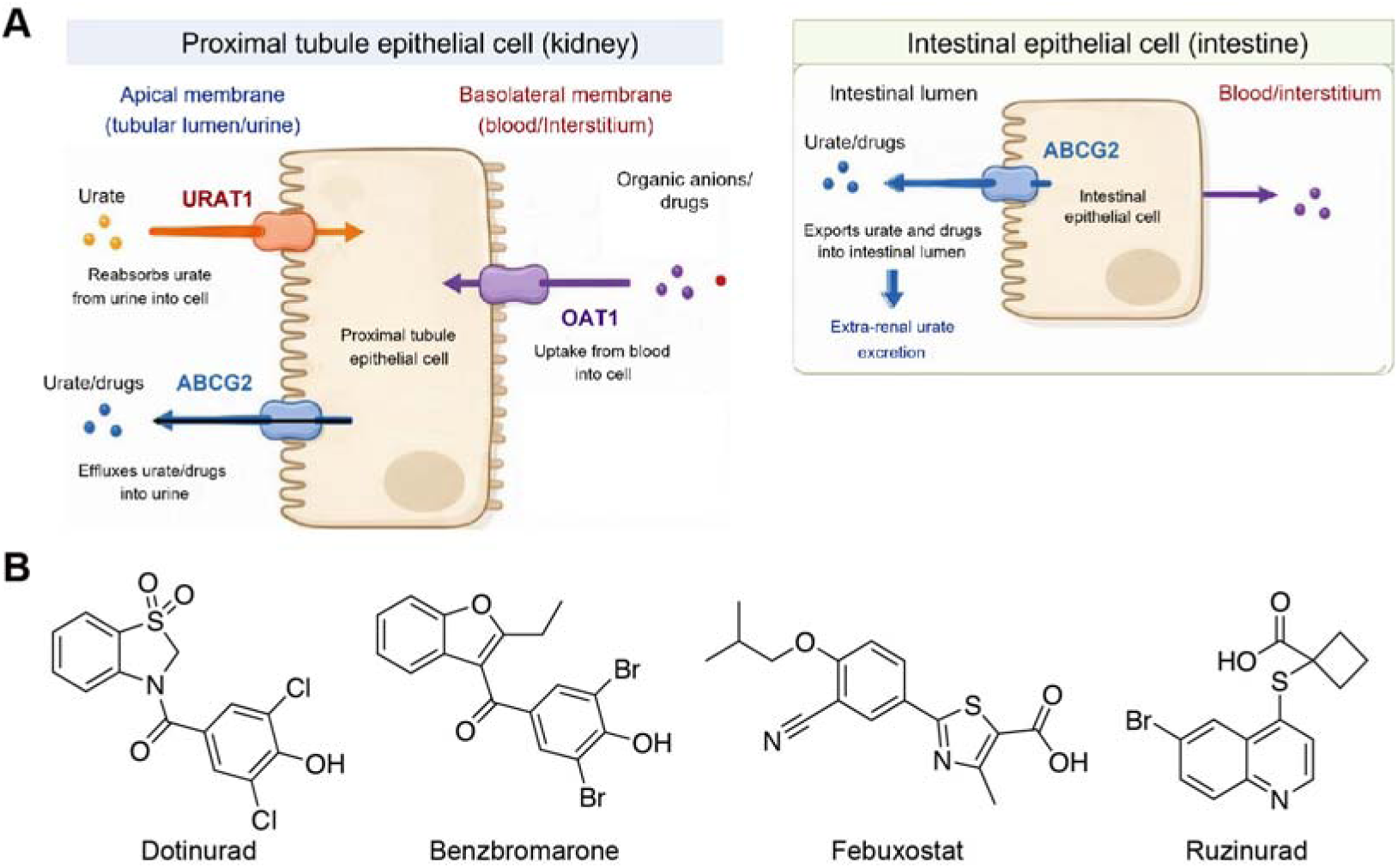
Urate transport pathways and the mechanistic basis of urate-lowering agents. **(A)** Schematic representation of polarized urate and drug transport in renal proximal tubular and intestinal epithelial cells. URAT1, located at the apical membrane of proximal tubular cells, mediates the reabsorption of urate from the tubular lumen into the cell, thereby promoting urate retention. ABCG2 mediates apical efflux of urate and selected drugs into the tubular lumen and contributes substantially to intestinal urate excretion. OAT1 mediates the basolateral uptake of circulating organic anions and many drugs into proximal tubular cells and thereby contributes to renal tubular secretion and transporter-dependent drug disposition. This simplified organization illustrates the pharmacological rationale for preferential inhibition of URAT1 while preserving ABCG2- and OAT1-mediated excretory pathways. **(B)** Chemical structures of four representative urate-lowering agents. Dotinurad, benzbromarone, and ruzinurad are uricosuric agents that promote renal urate excretion by inhibiting URAT1, with benzbromarone exhibiting broader transporter interactions and dotinurad/ruzinurad acting as selective URAT1 inhibitors. Febuxostat instead lowers urate production through inhibition of xanthine oxidoreductase.

Current small molecule urate-lowering therapies primarily reduce urate production or inhibit renal urate reabsorption (**Fig. 1B**), but clinically effective agents differ substantially in their pharmacological profiles. Benzbromarone is a classical, potent URAT1 inhibitor with broader activity against ABCG2 and OAT1, as well as the capacity to interfere with CYP2C9-mediated drug metabolism. These properties create the potential for both transporter- and metabolism-mediated drug interactions.^7,8^ Its use has been restricted or discontinued in several European countries because of rare but potentially severe hepatotoxicity; however, it remains approved and clinically used in several Asian countries, including China, where periodic liver-function monitoring is recommended.^9,10^ Febuxostat lowers serum urate primarily through selective, non-purine inhibition of xanthine oxidoreductase rather than through URAT1 blockade.^11^ Nevertheless, febuxostat potently inhibits the urate exporter ABCG2, an off-target effect that may partially oppose urate elimination and can produce clinically relevant pharmacokinetic interactions with ABCG2-substrate drugs including rosuvastatin.^12^ Therefore, more selective inhibition of URAT1 has emerged as an alternative pharmacological strategy. Dotinurad, approved in Japan in 2020 and China in 2024, inhibits URAT1 with an IC_50_ of 37.2 nM, whereas its inhibitory activities against ABCG2 (4.16 μM) and OAT1 (4.08 μM) are approximately 112-fold and 110-fold weaker, respectively.^7,13,14^ Dotinurad has demonstrated clinically effective urate lowering, including non-inferiority to benzbromarone in a Japanese phase 3 trial and a higher proportion of patients achieving serum urate ≤6.0 mg/dL than febuxostat 40 mg at week 24 in a Chinese phase 3 study.^15,16^ Ruzinurad sodium (SHR4640), another selective URAT1 inhibitor and recently approved in China, similarly shows limited activity toward ABCG2 and OAT1.^17,18^ Given its recent approval, long-term postmarketing safety data remain limited. Together, these compounds illustrate an emerging pharmacological profile in which potent URAT1 inhibition can coexist with substantially reduced activity against transporters involved in urate elimination and drug disposition. However, why chemically distinct urate-lowering agents display such divergent cross-transporter profiles remains poorly understood at the molecular level.

Recent structural studies have substantially advanced our understanding of urate recognition and transport. Cryo-electron microscopy structures captured human URAT1 in multiple transport states and in complexes with urate and chemically diverse inhibitors, including dotinurad, benzbromarone, lesinurad, and verinurad.^19–22^ These studies revealed a phenylalanine-rich central cavity and identified key polar residues involved in coupling ligand recognition to the urate/counter-anion exchange cycle.^19^ In particular, experimentally determined dotinurad- and benzbromarone-bound structures have established their principal recognition modes at URAT1. However, ruzinurad has not been structurally characterized at URAT1, and the four agents have not been compared across URAT1 and the major transporters relevant to their off-target pharmacology within a common structural framework. Structural coverage of these additional transporters remains incomplete. ABCG2 has been resolved in *apo*, nucleotide-bound, substrate-bound, turnover, and inhibitor-bound states, including complexes with Ko143-derived inhibitors, but no experimental ABCG2 structure is currently available for any of the four urate-lowering agents examined here.^23,24^ High resolution structures have defined substrate and inhibitor recognition in OAT1, including recent human OAT1 complexes with olmesartan and probenecid.^25,26^ Moreover, experimental structures represent discrete conformational states and cannot by themselves describe ligand reorientation, interaction persistence, adaptive pocket remodeling, or alternative metastable recognition states. Consequently, the molecular basis for the markedly different transporter profiles of benzbromarone, febuxostat, dotinurad, and ruzinurad remains unresolved.

To address this question, we systematically compared these four pharmacologically distinct urate-lowering agents across URAT1, ABCG2, and OAT1 using a unified structural and dynamic framework integrating experimental structures, structure-guided modeling, ensemble docking, and atomistic molecular dynamics (MD) simulations. We examined how aromatic and polar contacts were spatially organized and maintained or redistributed during ligand reorientation and pocket adaptation. Dotinurad provided a clear example of transporter-dependent recognition: it maintained a compact, distributed network overlapping the urate recognition region in URAT1, while exhibiting localized, asymmetric engagement in ABCG2 and adaptive repositioning in OAT1. Ruzinurad adopted distinct ionic and aromatic anchoring strategies across the three transporters, whereas benzbromarone and febuxostat more readily sustained persistent interaction networks in ABCG2 and OAT1. Together, these comparisons connect dynamic interaction topology—the spatial organization and persistence of ligand contacts—to transporter selectivity. This framework provides a structural rationale for preferential URAT1 inhibition with limited interference in urate elimination and drug disposition, and may guide the prioritization of selective uricosuric agents.

## 2. Materials and methods

### 2.1 Protein structure selection and model construction

#### URAT1

The native human URAT1 structures bound to benzbromarone (PDB code: 9JE0; 3.23 Å) and dotinurad (PDB code: 9JE1; 3.60 Å) served as primary experimental templates.^21^ To remedy the lack of a complete extracellular domain (ECD) in these entries, the benzbromarone-bound URAT1 structure (PDB code: 9IRX; 3.00 Å) was superposed onto each target structure to reconstruct the unresolved ECD and adjacent N-terminal segments.^27^ Missing loops were built *de novo* with Protein Linker Design and refined using Prime Refine Loops in Schrödinger Suite 2026-2. The ruzinurad-bound URAT1 complex was generated via the ensemble docking and induced-fit procedures described below.

#### ABCG2

Human ABCG2 was modeled as its physiological homodimer. To sample alternative central-cavity geometries, a receptor ensemble was constructed from inhibitor-bound structures with MZ29 (PDB code: 6ETI) and Ko143 (PDB code: 8PY4), a substrate-bound pre-translocation structure with estrone 3-sulfate (PDB code: 6HCO), and an inward-facing drug-bound structure with imatinib (PDB code: 6VXH).^23,24,28,29^ Antibody fragments and nonphysiological crystallization components were removed. Missing segments in the N-terminal region, the domain linkers, and intracellular loops were rebuilt against the full-length human ABCG2 sequence (UniProt Q9UNQ0) using Prime. Intraprotomer C592–C608 and interprotomer C603–C603 disulfide bonds were explicitly defined based on experimental annotations. Final models were verified for chain continuity, correct dimeric assembly, and unobstructed cavity access.

#### OAT1

The human OAT1 receptor ensemble was assembled from the inward-facing *apo* structure (PDB code: 9KKK), the probenecid-bound inhibitor structure (PDB code: 9KL5), and the olmesartan-bound structures (PDB codes: 9KLZ and 9UNX)^26^. Unresolved side chains and short loops were completed with Prime. The internal orthosteric cavity defined by the bound olmesartan or probenecid was used to guide grid placement and pose assessment.

### 2.2 Ensemble docking and induced-fit refinement

All receptor models were processed using the Protein Preparation Workflow in Schrödinger Suite 2026-2^30^. Protonation and tautomeric states of ionizable residues were assigned at pH 7.4 ± 1.0 using Epik, followed by hydrogen-bonding network optimization and restrained energy minimization. The N- and C-termini of the final constructs were capped with acetyl and N-methylamide groups, respectively. Three-dimensional structures of dotinurad, febuxostat, benzbromarone, and ruzinurad were retrieved from PubChem, and low-energy conformers, tautomers, and ionization states at physiological pH were generated via LigPrep and Epik using the OPLS4 force field.

Molecular docking was performed with Glide in Schrödinger Suite 2026-2^30^. For ligand-bound experimental structures, receptor grids were centered on the co-resolved ligand with an outer box extending ∼12 Å from the ligand centroid. For *apo* OAT1, grid centers were mapped from the aligned OAT1 cavities. For ABCG2, the search grid encompassed the central transmembrane cavity defined by the alternative templates. Docking workflows were validated by self-docking benzbromarone and dotinurad into URAT1, and redocking native ligands into representative ABCG2 and OAT1 structures to establish acceptable sampling and ranking criteria. Each ligand was docked into the multi-structure ensembles using Glide standard precision (SP) with expanded sampling, followed by extra-precision (XP) redocking of top candidates^31^.

To account for induced-fit pocket adaptation, nonredundant XP poses were refined using the Induced Fit Docking (IFD) protocol^32^, allowing residues within 5 Å of the ligand to reorganize. Prime MM-GBSA calculations were subsequently performed using the VSGB solvent model. Candidate poses were ranked by a consensus of IFDScore, XP GlideScore, MM-GBSA, ligand strain, and geometric plausibility (polar, aromatic, or halogen interactions). Two to three topologically distinct poses were retained for branched molecular dynamics (MD) simulations when experimental poses were unavailable.

### 2.3 All-atom molecular dynamics simulations

Membrane-protein systems were generated via CHARMM-GUI Membrane Builder^33^. Transporter–drug complexes were oriented according to the OPM database, embedding URAT1 and OAT1 as monomers, and ABCG2 as a homodimer, into a pre-equilibrated 1-palmitoyl-2-oleoyl-sn-glycero-3-phosphocholine (POPC) bilayer. Systems were solvated with explicit TIP3P water, neutralized, and supplemented with 0.15 mol/L NaCl. The protein, lipids, and ions were described by the CHARMM36m/CHARMM36 additive force fields, and ligand parameters were derived via CGenFF^34,35^. Simulations were executed using GROMACS 2026.1.^36^ Long-range electrostatics were evaluated via the particle mesh Ewald method (10 Å cutoff)^37^, and van der Waals interactions were smoothly switched off between 9 and 10 Å. Covalent bonds involving hydrogen atoms were constrained using LINCS, permitting a 2 fs integration time step^38,39^. Following steepest descent minimization, systems were equilibrated using the standard six-step CHARMM-GUI protocol. Temperature was maintained at 310 K using a velocity-rescaling thermostat^40^, and pressure was controlled at 1 bar via semi-isotropic stochastic cell-rescaling^41^. For experimental cryo-EM complexes, the native pose initiated the primary MD trajectory. For predicted complexes, independent simulation branches were initialized from the retained IFD poses with independent velocity assignments. Stable branches showing proper pocket retention were extended to 200−500 ns of unrestrained production simulation in the NPT ensemble.

### 2.4 Trajectory processing and analysis

Periodic boundary conditions were removed prior to analysis. Trajectory frames were aligned to the Cα atoms of the transmembrane helical core to filter out flexible loop fluctuations. System stability was evaluated via the root-mean-square deviation (RMSD) of the transmembrane domain and ligand heavy atoms, residue-wise root-mean-square fluctuation (RMSF), and radius of gyration. Non-covalent interaction networks (hydrogen bonds, salt bridges, stacking contacts, and halogen bonds) were monitored throughout the trajectories. Representative structures were captured via trajectory clustering. Ligand–protein and intraprotein contact persistence were quantified using gmx_RRCS based on the residue–residue contact score formalism^42^. The interface area was calculated using the program FreeSASA 2.0, using the Shrake-Rupley algorithm with a probe radius of 1.4 Å^43^. Visualizations were prepared using UCSF Chimera^44^, Chimera X^45^, and PyMOL.

## 3. Results

### 3.1 Distinct binding dynamics of the urate-lowering agents within URAT1

To examine the molecular basis of ligand recognition and potential substrate-site occlusion in URAT1, we combined 500 ns all-atom molecular dynamics simulations of the representative urate-lowering agents in an explicit membrane environment (**Figs. 2 and 3**) with structural comparisons to the urate-bound cryo-EM structure (PDB ID: 9IRW).^21,27^ Protein Cα RMSDs, calculated after exclusion of the extracellular domain, reached stable plateaus in all the simulation systems (**Fig. 2B**). Dotinurad and ruzinurad sampled relatively compact conformational ensembles, whereas benzbromarone displayed substantially greater conformational dispersion in the trajectory snapshots (**Fig. 2B, 2C**). Analysis of URAT1 residues within 5.0 Å of each ligand revealed distinct contact-chemistry profiles among the three urate-lowering agents (**Fig. 2D**). Dotinurad showed the greatest combined nonpolar contribution (43% aromatic and 34% hydrophobic; 23% polar/charged). The predominance of nonpolar contacts is consistent with its carboxylate-free scaffold and, together with the compact conformational ensemble observed in the trajectory analysis (**Fig. 2B, C**), supports a distributed recognition mode dominated by nonpolar contacts. Ruzinurad showed the largest polar/charged component (45%; 33% aromatic and 22% hydrophobic), consistent with its charge-assisted anchoring interactions, whereas benzbromarone exhibited an intermediate composition (38% aromatic, 27% hydrophobic, and 35% polar/charged), consistent with mixed aromatic anchoring and greater conformational heterogeneity. Collectively, these profiles reveal chemically distinct modes of URAT1 engagement and provide a framework for examining how each ligand occupies and occludes the substrate-recognition cavity.

**Figure 2.**
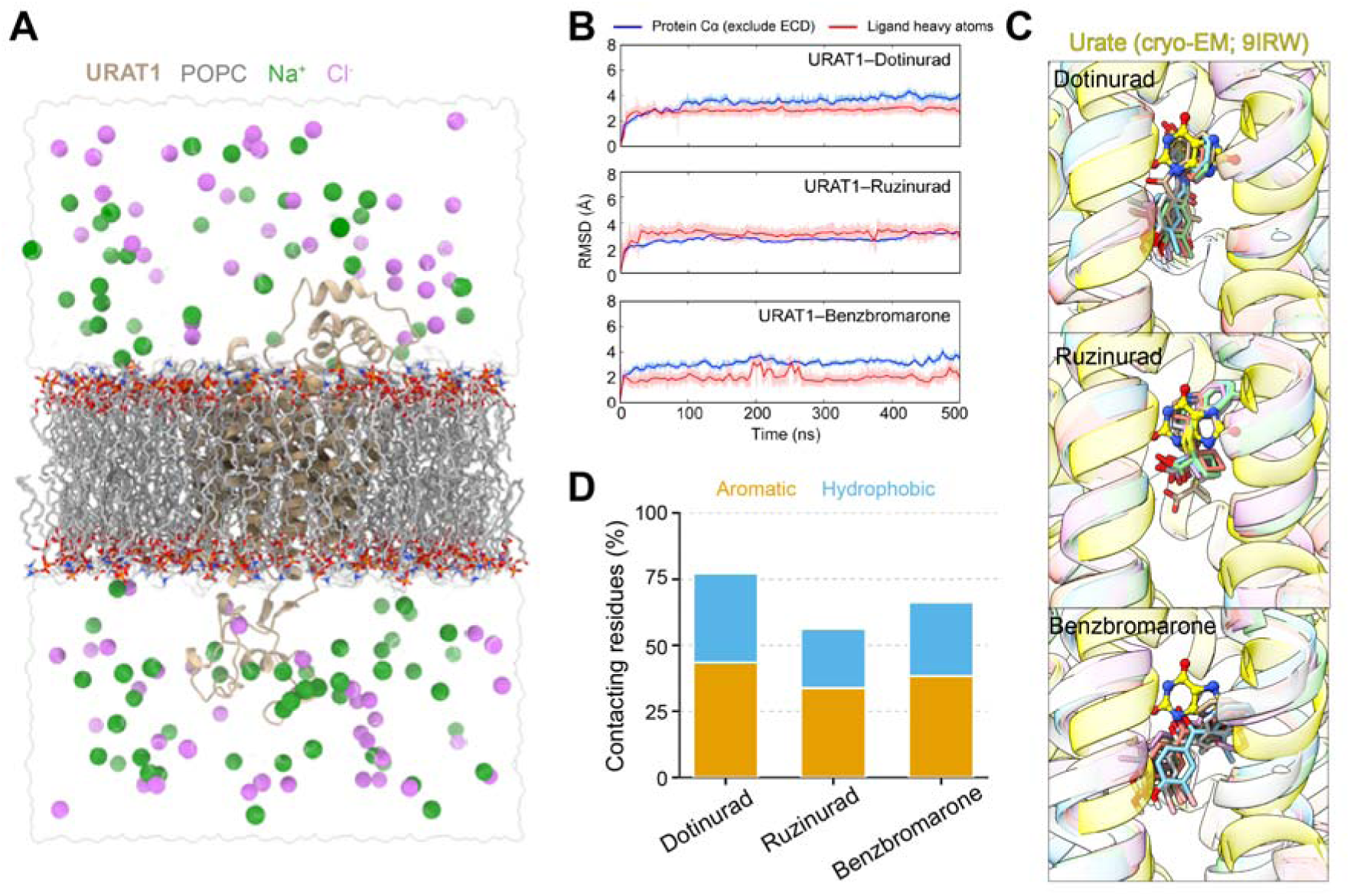
MD simulations of URAT1 in complex with the representative urate-lowering agents. (**A**) Representative membrane-embedded simulation system of the URAT1–benzbromarone complex. URAT1 is shown as a cartoon and embedded in a POPC lipid bilayer, surrounded by explicit TIP3P water and 0.15 M NaCl. Lipids are shown as sticks and ions as spheres; water molecules are omitted for clarity. (**B**) Root-mean-square deviation (RMSD) trajectories of the three URAT1–ligand systems during the 500 ns MD simulations. Blue and red traces represent the URAT1 Cα atoms excluding the extracellular domain and the ligand heavy atoms, respectively. Trajectories were aligned to the URAT1 transmembrane core before RMSD calculation. Thick lines indicate moving averages, whereas the corresponding light traces show the unsmoothed values. (**C**) Superposition of six representative ligand conformations extracted at 0, 100, 200, 300, 400, and 500 ns after alignment to the URAT1 transmembrane core. Urate from the cryo-EM structure of URAT1 (PDB ID: 9IRW) is overlaid as a ball-and-stick model with yellow carbon atoms, providing an experimental reference for spatial overlap with the inhibitors. Dotinurad remained compact and closely aligned with its cryo-EM-derived starting pose (PDB ID: 9JE1). Ruzinurad reorganized from its docked starting pose and converged into a compact bound ensemble, whereas benzbromarone retained its cryo-EM-derived central position (PDB ID: 9JE0) while sampling greater peripheral conformational dispersion than dotinurad and ruzinurad. URAT1 is shown as a semitransparent cartoon and the ligands as sticks. **(D)** Composition of URAT1 residues contacting each ligand within 5.0 Å, grouped as aromatic (F/Y/W; orange) or hydrophobic (L/I/V/M/A/G/P/C; blue), with the unfilled remainder representing polar/charged residues. Values represent averages from six evenly spaced snapshots collected between 250 and 500 ns. Dotinurad showed the greatest nonpolar contribution (43% aromatic and 34% hydrophobic), consistent with a compact, distributed recognition mode dominated by nonpolar contacts. Ruzinurad showed a larger polar/charged component (45%; 33% aromatic and 22% hydrophobic), whereas benzbromarone exhibited an intermediate composition (38% aromatic, 27% hydrophobic, and 35% polar/charged).

**Figure 3.**
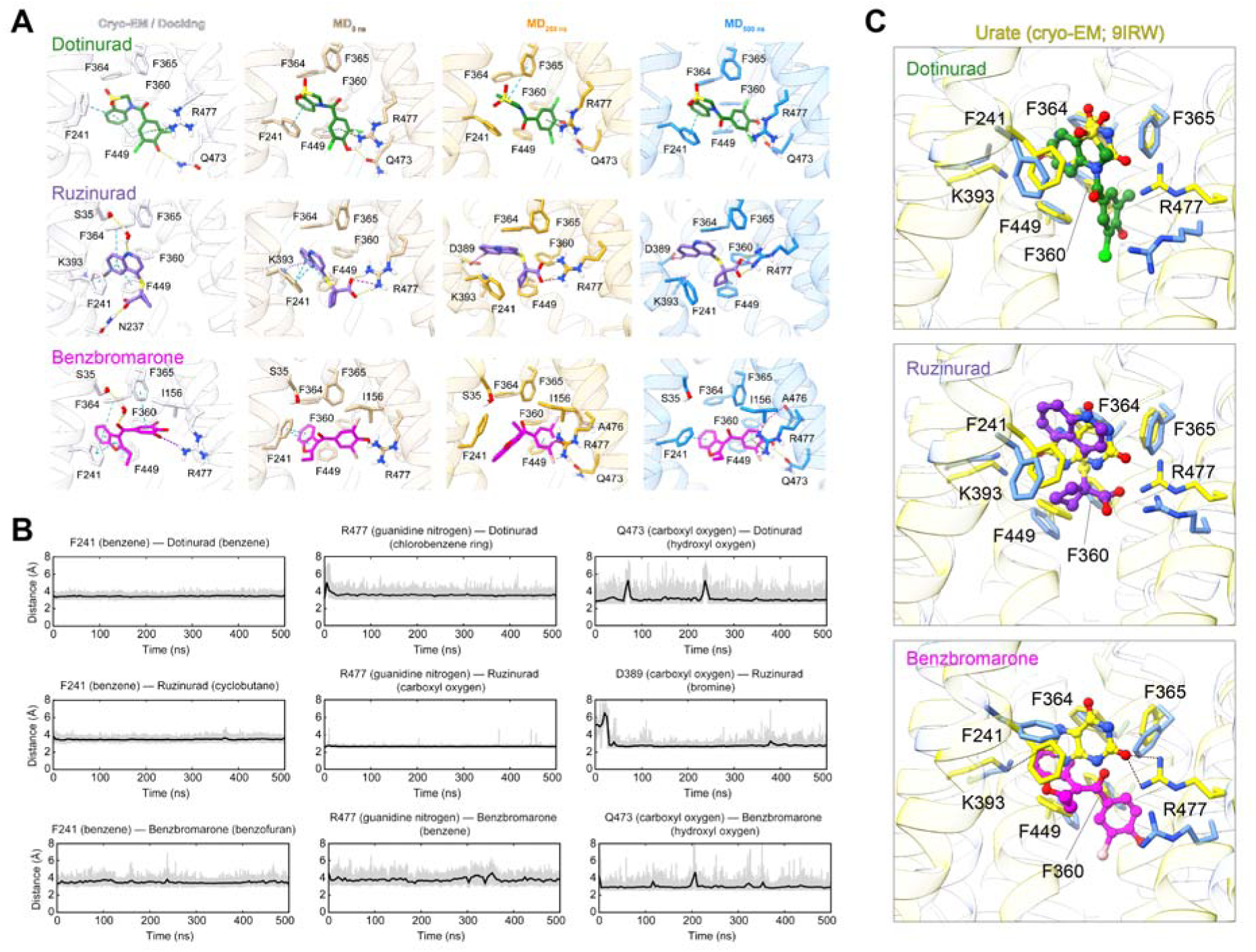
Dynamic binding modes of the representative urate-lowering agents at URAT1. (**A**) Comparison of cryo-EM-derived or docked starting poses with representative MD conformations at 0, 250, and 500 ns for dotinurad, ruzinurad and benzbromarone. (**B**) Time evolution of selected ligand–residue distances during 500 ns simulations. The monitored pairs report persistent aromatic or hydrophobic contacts involving F241 and F449, ligand-dependent interactions with R477 and Q473, and the predicted D389-associated contact of ruzinurad. The interacting atoms or functional groups used for each distance measurement are indicated above the corresponding plot. Black lines represent moving averages, whereas gray traces show the unsmoothed frame-by-frame distances. (**C**) Superposition of the 500 ns ligand poses with cryo-EM-resolved urate (PDB ID: 9IRW; yellow carbon atoms). Dotinurad and ruzinurad overlap more directly with urate, while benzbromarone shows partial overlap at an offset position.

The urate-bound reference defines a central recognition site in which F241, F360, F364, F365, and F449 enclose the substrate, while K393 and R477 coordinate its polar groups.^21,27^ All three compounds engaged this phenylalanine-rich cavity, but their larger scaffolds occupied different positions relative to urate and extended into the surrounding interaction environment (**Fig. 3A, C**). Dotinurad and ruzinurad overlapped more directly with the experimentally resolved substrate position, whereas benzbromarone adopted offset or extended geometries with partial overlap. Accordingly, their potential interference with urate recognition was examined through both spatial occupancy and engagement of the residues that define the substrate-binding site.

Dotinurad adopted the most compact conformational ensemble and remained closely aligned with its cryo-EM-derived pose.^21^ Its 1,1-dioxido-2,3-dihydro-1,3-benzothiazol-3-yl moiety remained tightly associated with F241 and was further enclosed by F360, F364, F365, and F449 **(Fig. 3A, B**). At the opposite end of the molecule, the 3,5-dichloro-4-hydroxyphenyl moiety was oriented toward Q473 and R477, with a polar contact to Q473 and an aromatic-ring-associated contact with R477. This bilateral distributed interaction pattern restricted both translational and rotational motions of the ligand and maintained its core at a nearly invariant position within the pocket. In the 500 ns superposition, the ligand core occupied a region overlapping the urate position, while the substituted phenyl group extended beyond the substrate site (**Fig. 3C**). Dotinurad thus combined direct spatial encroachment on the substrate-binding region with engagement of its surrounding aromatic and polar recognition elements, providing a structural basis for potential interference with urate accommodation.

Ruzinurad occupied the same broad substrate-recognition region through a different anchoring mechanism. Following reorganization of its initial docked orientation, its carboxylate group established a persistent ion pair with R477 (**Fig. 3A, B**). This interaction involved a residue that directly coordinates urate in the substrate-bound structure, linking ligand stabilization to a shared recognition determinant. The 6-bromoquinoline and cyclobutane-containing scaffold contacted the surrounding phenylalanines (F241, F360, F364, F365, and F449), while K393 contributed an additional local contact. A recurrent D389–bromine contact developed early in the simulation and was subsequently maintained. Local quinoline reorientation occurred without loss of the R477–carboxylate interaction. The endpoint pose overlapped the urate-binding region in an orientation distinct from that of dotinurad (**Fig. 3C**), suggesting that charge-assisted anchoring and aromatic enclosure jointly supported occupation of the substrate-recognition site.

Benzbromarone maintained its cryo-EM-derived central position while showing greater local adaptability.^27^ Its benzofuran scaffold sampled alternative contacts involving F241 and F449 or F360 and F364, whereas interactions with Q473, the backbone of A476, and R477 reorganized during the trajectory (**Fig. 3A, B**). The peripheral dibromohydroxybenzoyl region consequently accommodated more than one local interaction geometry. Relative to urate, the endpoint pose was offset and overlapped only part of the substrate position, while spanning adjacent space within the shared aromatic cavity (**Fig. 3C**). This arrangement remained compatible with substrate-site interference through sustained cavity occupancy. Published structures place benzbromarone at the urate-binding site in inward-facing URAT1 and support inhibition involving both substrate recognition and transporter conformational cycling.^27^ The importance of its aromatic contacts is further supported by the reported F360T mutation, which reduced benzbromarone potency while retaining urate uptake activity.^27^

Across the three systems, persistent F241 contacts linked ligand binding to the aromatic framework that recognizes urate, whereas R477 engagement distinguished their modes of stabilization (**Fig. 3B**). Dotinurad and ruzinurad combined relatively direct substrate-region occupancy with sustained interactions involving this polar recognition environment. Benzbromarone maintained an adaptable, offset geometry within the same cavity. These findings suggest that potential interference with urate transport depends on how a compound engages the substrate-recognition architecture and occupies the surrounding cavity, rather than on spatial overlap alone.

Collectively, the simulations reveal distinct molecular strategies for URAT1 recognition: distributed geometric complementarity for dotinurad, charge-assisted stabilization for ruzinurad, and partial overlap and adaptable aromatic anchoring for benzbromarone. Although differences among experimental assay formats limit direct comparisons of reported potency, the observed binding dynamics are qualitatively consistent with the URAT1 pharmacology of the three compounds.^11,46^ The compact and persistent binding of dotinurad and the R477-anchored binding of ruzinurad are consistent with their reported potent nanomolar inhibition of URAT1. Benzbromarone likewise maintained stable aromatic anchoring within the substrate-recognition cavity, compatible with its established URAT1 inhibitory activity despite an offset, partially overlapping pose relative to urate.

### 3.2 Molecular recognition of benzbromarone and febuxostat by ABCG2

To delineate how chemically distinct urate-lowering agents engage ABCG2, we subjected benzbromarone- and febuxostat-bound ABCG2 homodimers to all-atom MD simulations in explicit membrane environments (**Fig. 4**). For febuxostat, two docking poses related primarily by an end-to-end flip within the central cavity were simulated independently to assess the orientational tolerance and robustness of its binding mode. Across all three systems, the Cα RMSD of ABCG2, calculated after excluding the extracellular domains of both protomers, remained low and stable. Over the final 100 ns of each trajectory, the RMSD values were 2.60 ± 0.20 Å for the benzbromarone-bound complex, 3.20 ± 0.20 Å for febuxostat pose 1, and 2.50 ± 0.10 Å for febuxostat pose 2, consistent with preservation of the overall transmembrane architecture throughout the simulations (**Fig. 4C, E**).

**Figure 4.**
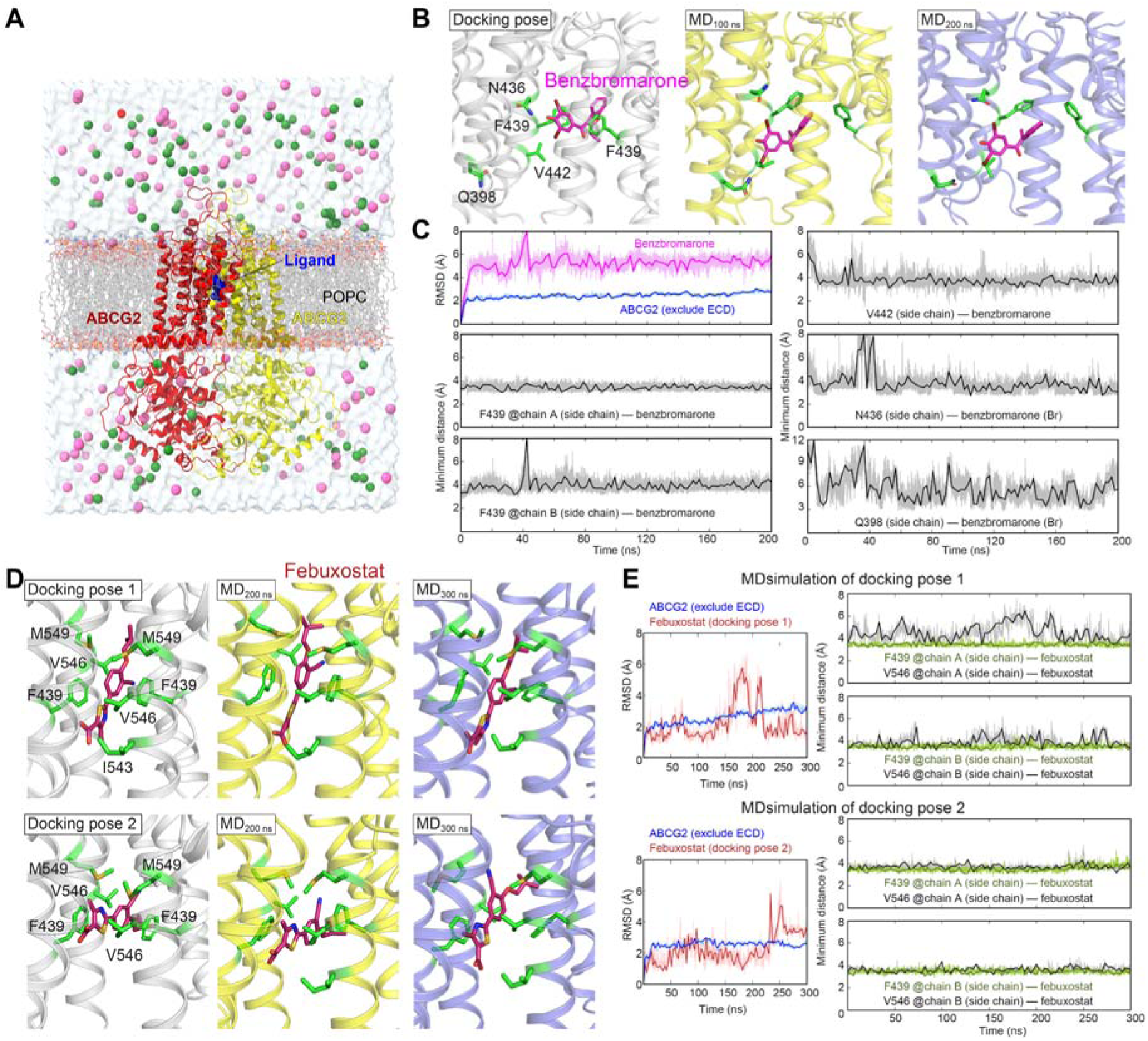
Distinct recognition modes of benzbromarone and febuxostat in ABCG2 revealed by MD simulations. **(A)** Representative membrane-embedded simulation system of the ABCG2 homodimer–ligand complex. ABCG2 is shown as a cartoon representation, with the two protomers colored red and yellow, while the bound ligand is highlighted in blue. **(B)** Representative conformations of benzbromarone at the docking stage and after 100 and 200 ns of MD simulation. **(C)** Stability analysis of the ABCG2–benzbromarone complex. The RMSD values of ABCG2 (excluding the extracellular domain) and benzbromarone are shown (left). Time-dependent minimum distances between the non-hydrogen atoms of benzbromarone and key residues, including F439, V442, N436, and Q398, are shown (right), demonstrating persistent ligand–protein interactions throughout the simulation. **(D)** Representative conformations from the initial docking pose and at 200 and 300 ns of febuxostat within the ABCG2 cavity. Two representative docking poses were subjected to MD simulations. Febuxostat (magenta sticks) interacts with multiple hydrophobic residues including F439, V546, M549 and I543, with distinct orientations depending on the initial docking configuration. **(E)** Stability evaluation of the two febuxostat-binding modes. RMSD analysis of ABCG2 and febuxostat is shown for each docking pose. Minimum distance analyses between the non-hydrogen atoms of febuxostat and two residues (F439 and V546) from both protomers demonstrate sustained interactions, supporting the dynamic accommodation of febuxostat within the ABCG2 transmembrane cavity, especially for binding mode 2.

Benzbromarone underwent substantial reorganization relative to its initial docked pose. Its heavy-atom RMSD increased to approximately 5 Å during the early phase of the trajectory and subsequently converged to a stable plateau of 5.3 ± 0.4 Å over the final 100 ns, demonstrating that the ligand departed from the starting docking orientation but rapidly adopted a distinct and localized binding configuration rather than undergoing continuous displacement within the cavity **(Fig. 4B, C**). In this stabilized configuration, benzbromarone occupied the central cavity at the dimer interface, corresponding to the substrate-binding region defined by previous cryo-EM studies of ABCG2.^23^ The benzofuran moiety was sandwiched between the F439 side chains from the two protomers, with minimum distances of 3.90 ± 0.29 and 3.45 ± 0.19 Å, respectively, thereby forming an aromatic clamp across the twofold axis. The two bromine substituents of the dibromohydroxyphenyl moiety projected toward a polar region contributed predominantly by one protomer. One bromine maintained a short Br···O contact with the side-chain carbonyl oxygen of N436, with an average distance of 3.3 Å, consistent with a potential halogen-bonding interaction. The second bromine remained in the vicinity of Q398 but displayed a longer and more variable separation of approximately 5.2 Å. Additional contacts with V442, V546, T542, S440, F545, M541, and M549 from the two protomers completed a densely packed aromatic, hydrophobic, and polar environment (**Fig. 4B, C**). This interaction network overlaps with residues previously identified as components of the ABCG2 substrate-binding cavity^23^ and is consistent with persistent inhibitory occupancy of the central cavity.

Rather than relying on a rigid directional anchor, febuxostat was stabilized primarily by broad aromatic and hydrophobic enclosure, with only a transient hydrogen bond to N436. This non-directional stabilization allowed the ligand to retain considerable internal mobility: although the ligand RMSD remained low overall, it exhibited recurrent rotational excursions reaching ∼7 Å, reflecting reorientation within the cavity rather than departure from it. This mobile-yet-persistent behavior was reproduced in both independent docking poses, indicating a robust binding mode (**Fig. 4E**).

Febuxostat adopted a distinct interprotomer recognition mode dominated by extensive aromatic and hydrophobic contacts. In both simulations, the ligand bridged the twofold axis and simultaneously engaged the F439 and V546 side chains from the two protomers, with additional contributions from V442, I543, M549, and L555 (**Fig. 4D, E**). Importantly, the two starting poses did not occupy distinct subsites but were related mainly by an end-to-end reversal of the ligand orientation within the same cavity. Both flip-related orientations remained accommodated during the simulations and preserved comparable cross-dimer contact networks, indicating substantial orientational tolerance within the approximately twofold-symmetric binding environment (**Fig. 4D**). The ligand RMSD remained low overall, with values of 2.2 ± 1.1 Å and 2.3 ± 1.0 Å for poses 1 and 2, respectively, although transient excursions of up to approximately 6.7 Å reflected rotational reorientation within the pocket rather than ligand dissociation (**Fig. 4E**). Consistent with this interpretation, the F439 side chain from each protomer remained within approximately 3.5 Å of febuxostat, whereas the corresponding V546 contacts were maintained at approximately 3.7–4.1 Å. Unlike benzbromarone, febuxostat lacked a persistent directional anchor and instead relied on broad, largely non-directional enclosure by the interprotomer cavity (**Fig. 4B, 4D**). This dual-orientation accommodation may allow febuxostat to preserve extensive cavity contacts while retaining internal mobility, providing a plausible structural basis for its potent inhibition of ABCG2.

Collectively, these simulations reveal two distinct but persistent modes of ABCG2 engagement. Benzbromarone adopts a comparatively constrained configuration reinforced by cross-dimer aromatic packing and a potential directional bromine-associated interaction, whereas febuxostat achieves persistent occupancy through extensive interprotomer surface complementarity that tolerates orientation reversal. Both compounds therefore exploit the approximately twofold-symmetric central cavity to maintain interactions across the dimer interface, despite differing substantially in their internal dynamics. This persistent interprotomer engagement is consistent with their potent inhibition of ABCG2-mediated urate transport, with reported IC_50_ values of 0.20 and 0.027 μM for benzbromarone and febuxostat, respectively^11^, and provides a structural reference for understanding the weaker ABCG2 engagement of the more selective URAT1 inhibitors.

### 3.3 Divergent ABCG2 engagement by dotinurad and ruzinurad

To further define how the more selective URAT1 inhibitors interact with ABCG2, two independently docked configurations of dotinurad and ruzinurad were subjected to 500 ns MD simulations in the ABCG2 homodimer (**Figs. 5 and 6**). Across all four simulations, the ABCG2 transmembrane scaffold remained comparatively stable, with protein Cα RMSDs generally confined to approximately 2.5–4.0 Å. The ligands, however, exhibited substantially different pose-dependent dynamics and patterns of interaction with the two ABCG2 protomers. In contrast to the persistent and comparatively consolidated interprotomer engagement observed for benzbromarone and febuxostat (**Fig. 4**), dotinurad and ruzinurad remained accommodated within the central cavity through more dynamically redistributed interaction networks.

**Figure 5.**
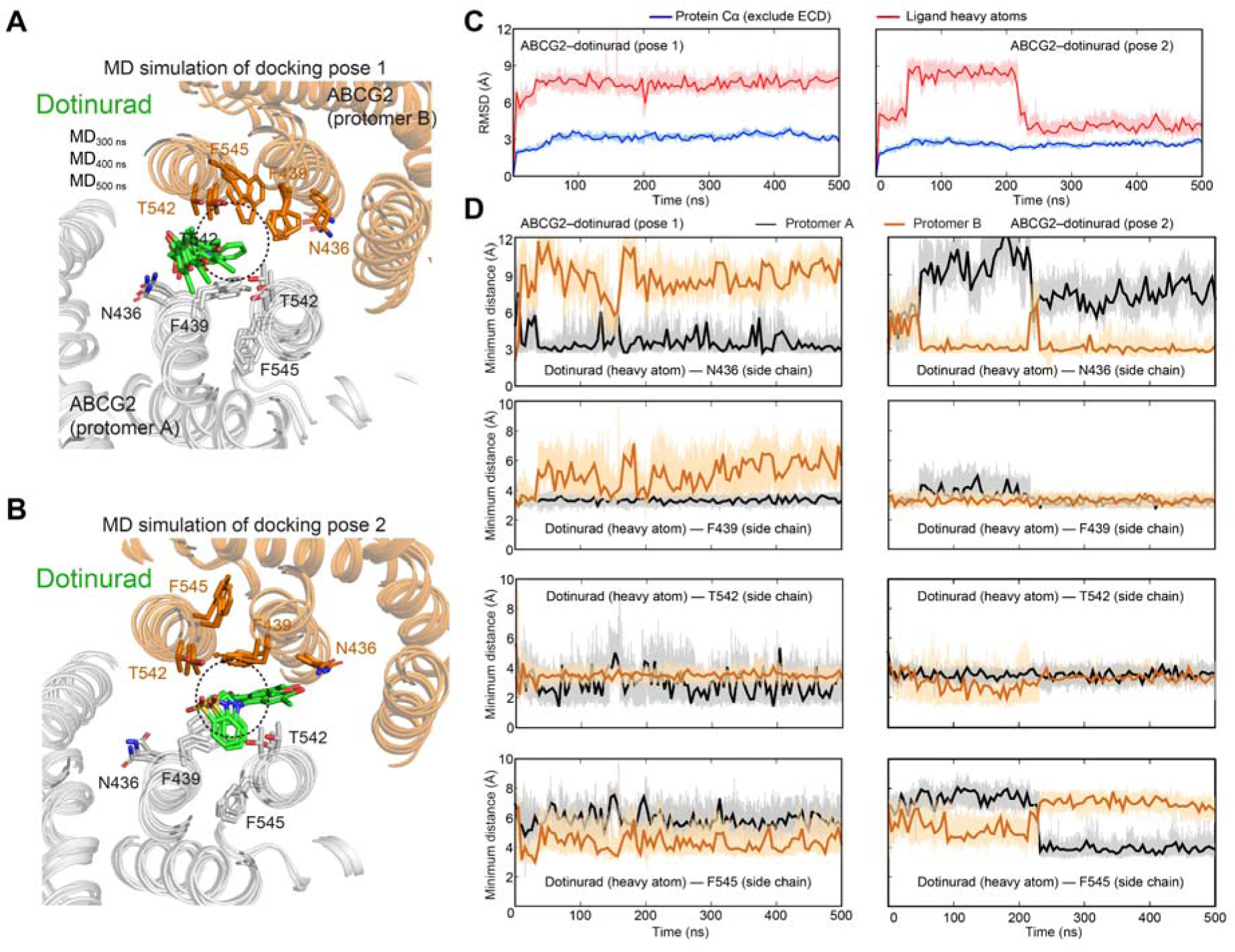
Dynamic recognition of dotinurad within the ABCG2 central cavity. **(A, B)** Late-stage conformational ensembles of dotinurad derived from two independently simulated docking poses. Representative conformations extracted at 300, 400, and 500 ns were superimposed after alignment of the transmembrane domains of the ABCG2 dimer. ABCG2 protomers A and B are shown in gray and orange, respectively, and dotinurad is shown as green sticks. Selected residues lining the central cavity, including N436, F439, T542, and F545 from the two protomers, are displayed as sticks. The two simulations reveal distinct orientations of dotinurad within the dimeric cavity and asymmetric engagement of the two protomers. **(C)** RMSD trajectories of the ABCG2–dotinurad complexes during the MD simulations initiated from docking poses. Blue traces represent ABCG2 Cα atoms excluding the extracellular domain, whereas red traces represent dotinurad heavy atoms. The protein backbone remained comparatively stable in both simulations, whereas dotinurad displayed greater positional variability. **(D)** Time-dependent minimum distances between dotinurad heavy atoms and the side chains of N436, F439, T542, and F545 from protomers A and B. Black and orange traces correspond to protomers A and B, respectively. The distance profiles reveal persistent but asymmetric interactions with the central aromatic/hydrophobic environment together with dynamic redistribution of contacts between the two protomers. Solid traces indicate smoothed trajectories, with the corresponding light traces showing the unsmoothed values.

**Figure 6.**
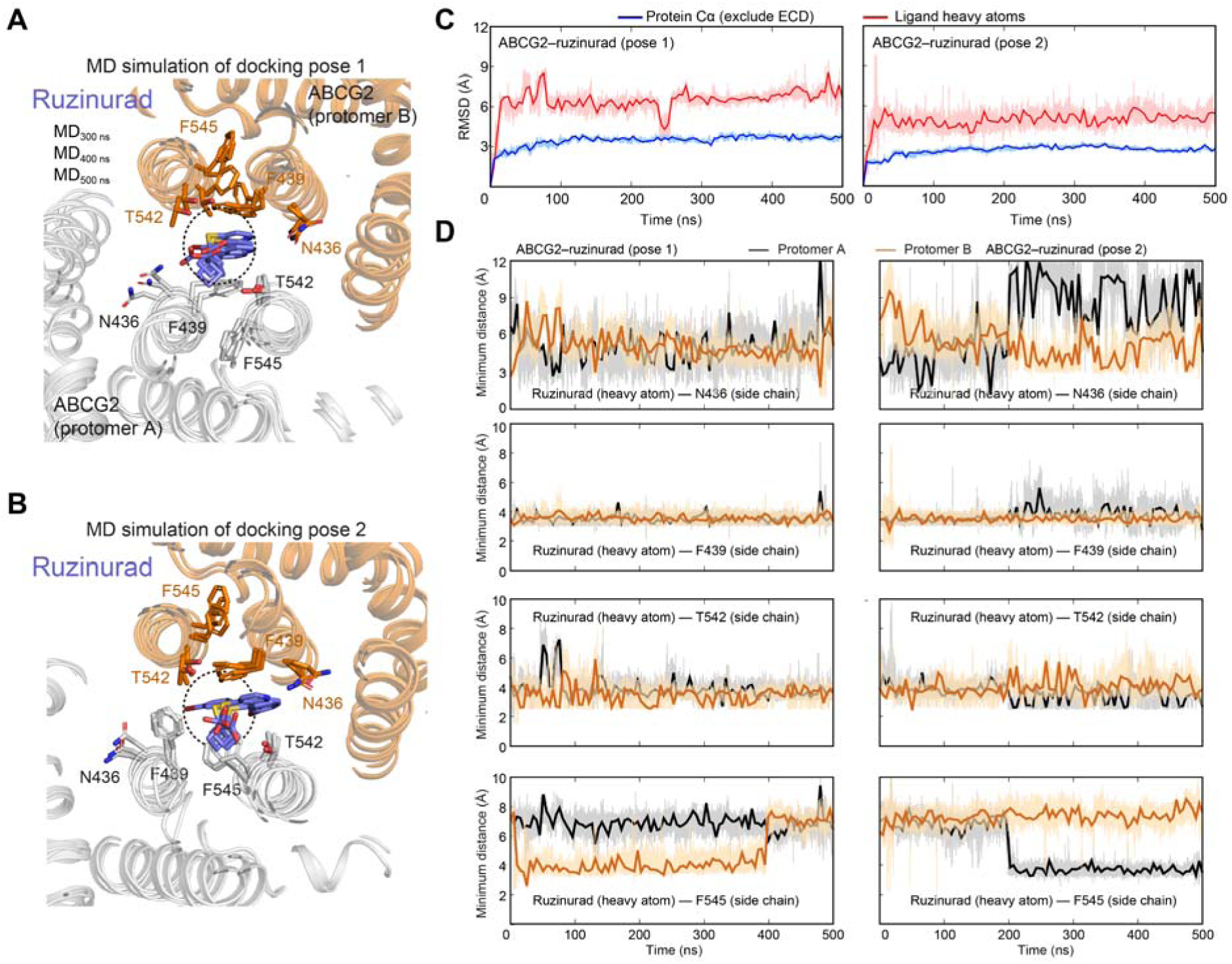
Cross-protomer recognition of ruzinurad within the ABCG2 central cavity. **(A, B)** Late-stage conformational ensembles of ruzinurad derived from two independently simulated docking poses. Representative conformations extracted at 300, 400, and 500 ns were superimposed after alignment of the transmembrane domains of the ABCG2 dimer. ABCG2 protomers A and B are shown in gray and orange, respectively, and ruzinurad is shown as purple-blue sticks. Selected cavity residues, including N436, F439, T542, and F545 from both protomers, are displayed as sticks. In both simulations, ruzinurad remains positioned near the dimeric central cavity and samples an aromatic-rich environment contributed by the two protomers, although the relative contributions of individual residues remain dynamically variable. **(C)** RMSD trajectories of ABCG2 and ruzinurad during the MD simulations. Blue traces represent ABCG2 Cα atoms excluding the extracellular domain, whereas red traces represent ruzinurad heavy atoms. The ABCG2 transmembrane scaffold remains stable, whereas ruzinurad undergoes substantial early-stage adaptation followed by continued local conformational fluctuations within the central cavity. **(D)** Time-dependent minimum distances between ruzinurad heavy atoms and the side chains of N436, F439, T542, and F545 from protomers A and B. Black and orange traces correspond to protomers A and B, respectively. F439 and T542 maintain close ligand proximity from both sides of the dimer over substantial portions of the trajectories, whereas contacts involving N436 and F545 show greater protomer- and pose-dependent variability. Together, these profiles indicate that ruzinurad is accommodated by a junction-centered aromatic environment with exchangeable polar contacts. Solid traces denote smoothed trajectories, with the corresponding light traces showing the unsmoothed values.

Dotinurad showed pronounced pose-dependent behavior (**Fig. 5A–C**). In the simulation initiated from docking pose 1, the ligand underwent an early displacement from the starting configuration and subsequently maintained a relatively stable RMSD plateau of approximately 7–8 Å, indicating formation of a reorganized but persistent cavity-bound state rather than progressive ligand escape. The second docking pose followed a markedly different trajectory. Its ligand RMSD initially increased to approximately 8–9 Å and remained at this level for the first ∼200–230 ns, followed by a relatively abrupt decrease to approximately 4 Å. The lower-RMSD state persisted through the remainder of the 500 ns trajectory (**Fig. 5C**). Superposition of the 300, 400, and 500 ns conformations similarly showed that both trajectories ultimately retained dotinurad within the central ABCG2 cavity, but in distinct orientations relative to the two protomers (**Fig. 5A, B**). Thus, the large absolute RMSD values primarily report reorganization relative to the initial docking poses rather than continuous ligand instability.

The residue-distance profiles provide a more direct description of this pose dependence (**Fig. 5D**). F439 remained one of the most consistently proximal aromatic residues, with minimum ligand–side-chain distances generally within approximately 3–4 Å in the more closely engaged protomer and only modestly larger distances in the opposing chain. T542 likewise remained close to dotinurad over substantial portions of both trajectories, typically within approximately 3–5 Å. In contrast, N436 displayed pronounced protomer asymmetry. In pose 1, N436 from one protomer remained predominantly within approximately 3–4 Å of the ligand, whereas the corresponding residue from the opposite protomer was generally more distant, frequently at ∼6–9 Å. In pose 2, one N436 contact remained near ∼3–4 Å while the reciprocal N436 environment became substantially more distant, reaching approximately 7–10 Å during parts of the trajectory. F545 showed complementary pose-dependent behavior. Most notably, during the major rearrangement of pose 2 at ∼220–250 ns, the distance between dotinurad and F545 from one protomer decreased from approximately 7–8 Å to ∼3–4 Å and remained short thereafter. This transition coincided temporally with the decrease in ligand RMSD, directly linking the conformational reorganization of dotinurad to redistribution of its protomer-specific cavity contacts. These observations indicate that dotinurad is not simply weakly or transiently retained by ABCG2. Rather, it can establish stable local interactions within the central cavity, but the composition of this interaction network is strongly dependent on ligand orientation and protomer identity. Persistent proximity to F439 and T542 provides a common interaction framework, whereas N436- and F545-associated contacts are redistributed between alternative states. Dotinurad recognition by ABCG2 is therefore best described as pose-dependent asymmetric accommodation, in which intrapocket reorganization exchanges individual contacts without loss of overall cavity occupancy. This pose-dependent, asymmetric contact pattern differs from the more persistent interprotomer engagement of benzbromarone and febuxostat, supporting the limited interference of dotinurad with ABCG2-mediated urate efflux (**Fig. 4**).

Ruzinurad exhibited a distinct form of dynamic ABCG2 recognition (**Fig. 6**). Both starting configurations remained associated with the central dimer cavity throughout the 500 ns simulations, but the extent of reorganization differed between the two poses. In pose 1, the ligand RMSD increased rapidly during the early trajectory and subsequently fluctuated predominantly around approximately 6–7 Å, with a transient decrease near ∼230 ns followed by recovery of the reorganized state. Pose 2 displayed less pronounced global displacement, with the ligand RMSD remaining largely within approximately 4.5–5.5 Å after the initial adaptation (Fig. 6C). Despite these differences relative to their respective starting structures, the late-stage 300, 400, and 500 ns conformations remained concentrated within the same central cavity and continued to contact residues contributed by both ABCG2 protomers (**Fig. 6A, B**).

The interaction-distance profiles further distinguish ruzinurad from dotinurad (**Fig. 6D**). F439 showed the most consistent bilateral proximity: ligand–F439 minimum distances from both protomers remained predominantly around 3–4 Å in both simulations, interrupted only by relatively brief excursions. T542 also remained close to the ligand, generally within approximately 3–5 Å, indicating that the central F439/T542-containing environment contributes recurrently to ruzinurad confinement. By contrast, N436 and F545 were more strongly pose- and protomer-dependent. In pose 2, for example, the distance to N436 from one protomer increased from approximately 3–5 Å during the early simulation to ∼8–11 Å after ∼200 ns, whereas the distance to F545 from the same side decreased from approximately 7–8 Å to ∼3–4 Å over a similar time window. Pose 1 displayed a related but less abrupt redistribution: one F545 side chain remained within approximately 4–5 Å over much of the trajectory before becoming more distant late in the simulation, while the reciprocal F545 interaction remained weaker. These reciprocal distance changes indicate that ruzinurad can exchange individual polar and aromatic contacts while preserving its overall cross-protomer cavity occupation. Consequently, ruzinurad is characterized by junction-centered aromatic confinement with dynamically exchangeable cross-protomer contacts. Its recurrent bilateral proximity to F439, together with persistent or recurrent T542 engagement, restricts the ligand within the central cavity, whereas N436- and F545-associated contacts reorganize according to the ligand orientation. Importantly, none of these polar interactions behaves as a single invariant directional anchor throughout both trajectories. Ruzinurad therefore differs mechanistically from dotinurad: dotinurad displays stronger pose-dependent asymmetry and a discrete intrapocket transition associated with pronounced redistribution of protomer-specific contacts, whereas ruzinurad retains broader bilateral engagement of the ABCG2 dimer while accommodating local exchange among individual residues.

Together, the dotinurad and ruzinurad simulations identify distinct ABCG2 recognition patterns with pose-dependent reorganization of local contacts. Dotinurad is locally stabilized but exhibits substantial pose dependence and asymmetric redistribution of contacts between the two protomers. Ruzinurad retains more continuous cross-protomer confinement, particularly through the F439/T542-containing central environment, but lacks a dominant and persistently maintained polar anchor. Neither compound reproduces the persistent cross-dimer aromatic/hydrophobic enclosure observed for benzbromarone and febuxostat. This distinction is qualitatively consistent with their pharmacological profiles. Dotinurad inhibits ABCG2 with an IC_50_ of approximately 4.16 μM, compared with 37.2 nM for URAT1—an approximately 112-fold difference in inhibitory potency—whereas benzbromarone and febuxostat inhibit ABCG2 much more strongly, with reported IC_50_ values of approximately 0.20 and 0.027 μM, respectively. The weaker ABCG2 activity of the selective URAT1 inhibitors is therefore associated with localized or dynamically exchangeable contacts, compared with the more persistent interprotomer engagement of benzbromarone and febuxostat.

### 3.4 Two dynamic classes of ligand recognition by OAT1

To examine the potential engagement of OAT1 by chemically distinct urate-lowering agents, OAT1 complexes with benzbromarone, febuxostat, dotinurad, and ruzinurad were subjected to 500 ns all-atom MD simulations (**Fig. 7**). The transporter remained conformationally stable in all four systems. After alignment to the corresponding 250-ns structures, the OAT1 Cα RMSD values remained within approximately 1.2–2.2 Å over the 250–500 ns interval, indicating that the observed differences arose primarily from ligand motion within a stable protein framework. The four ligands separated into two dynamic classes. Benzbromarone and febuxostat retained compact late-stage conformational ensembles, with mean heavy-atom RMSD values of 1.12 and 1.42 Å, respectively, relative to their 250 ns conformations (**Fig. 7B**). Ruzinurad showed intermediate positional variability, with a mean RMSD of 2.20 Å, whereas dotinurad underwent the largest reorientation, with a mean RMSD of 4.76 Å (**Fig. 7B**). The latter two ligands nevertheless remained within the same internal cavity, indicating adaptive remodeling of OAT1-bound states rather than unequivocal ligand dissociation. This distinction is also apparent from the RMSD and conformational-ensemble analyses (**Fig. 7A, B**).

**Figure 7.**
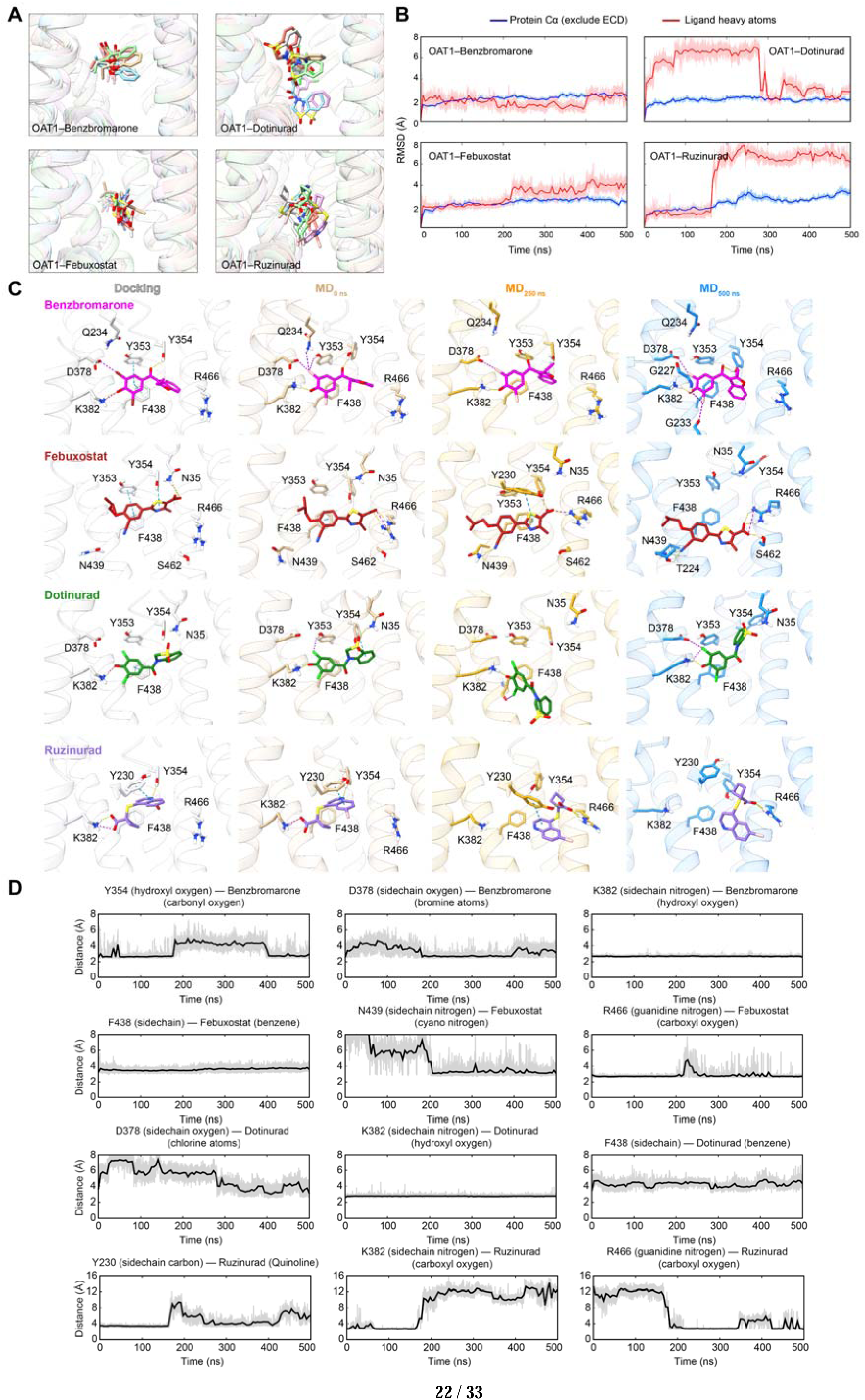
Interaction dynamics underlying differential recognition of urate-lowering agents by OAT1. **(A)** Ligand conformational ensembles extracted from 500 ns MD trajectories after alignment of the OAT1 transmembrane region. Benzbromarone and febuxostat maintained relatively compact conformational distributions, whereas dotinurad and ruzinurad sampled broader ligand orientations, indicating distinct levels of structural compatibility within the OAT1 cavity. **(B)** RMSD trajectories of OAT1–ligand complexes during 500 ns MD simulations. Blue and red traces represent OAT1 Cα atoms excluding the extracellular domain and ligand heavy atoms, respectively, relative to the starting conformations. The transporter backbone remained stable in all systems, whereas ligand RMSD revealed compound-dependent dynamic behaviors. (**C**) Representative views of the OAT1 binding pocket for benzbromarone, febuxostat, dotinurad, and ruzinurad. Ligands and selected pocket residues are shown as sticks, and OAT1 is displayed as a semitransparent cartoon. Dashed lines indicate the principal noncovalent contacts identified in each snapshot. **(D)** Time-dependent monitoring of representative ligand–residue distances involving Y230, Y354, D378, K382, F438, N439, and R466, illustrating ligand-specific interaction persistence and adaptation within the same OAT1 cavity.

Analysis of representative structures showed that all four ligands occupied an overlapping aromatic–hydrophobic cavity bordered by a chemically heterogeneous polar region. F438, F442, Y230, W346, Y353, and Y354 formed the principal aromatic environment, while L28, M31, A32, and I226 contributed to the surrounding hydrophobic surface (**Fig. 7C**). N35, T224, D378, K382, N439, S462, and R466 provided alternative polar interaction sites. Thus, the four compounds shared a common cavity but differed in the number, persistence, and interchangeability of their anchoring contacts.

Benzbromarone retained the most persistent late-stage binding geometry. Its conformations remained closely clustered, consistent with the mean ligand RMSD of 1.12 Å (**Fig. 7B**). This positional persistence was supported by a multipoint interaction network involving D378, K382, and several aromatic residues (**Fig. 7C, D**). One bromine substituent remained close to the D378 side-chain carboxylate in all six sampled structures, with a mean Br···O distance of 2.95 Å. These values support a directional halogen-bond-compatible contact. At the opposite end of the ligand, the K382 side-chain nitrogen remained approximately 2.5–2.8 Å from the benzbromarone hydroxyl oxygen throughout the trajectory, consistent with a persistent hydrogen-bond-compatible interaction. The Y354–carbonyl distance was approximately 2.5–3.0 Å during the early and late portions of the trajectory but increased to approximately 4–5 Å during the middle interval. Over the same period, the D378–bromine distance shortened from approximately 3.5–4.5 Å to approximately 2.5–3.0 Å. These reciprocal changes indicate local exchange between Y354- and D378-associated contacts while the K382 anchor remained intact. The aromatic scaffold was further enclosed by Y230, Y353, Y354, and F438 in all six sampled structures. Benzbromarone therefore adopted a halogen-assisted, multiply anchored recognition mode, in which a persistent K382 polar contact and broad aromatic enclosure buffered local rearrangements of the dibrominated region.

Febuxostat also retained a compact OAT1-bound state, with a mean late-stage RMSD of 1.42 Å, but relied on a different combination of polar and aromatic interactions (**Fig. 7B**). The febuxostat carboxylate remained close to R466 for most of the trajectory, with a guanidinium nitrogen–carboxyl oxygen distance of approximately 2.5–3.0 Å, consistent with a persistent charge-assisted interaction (**Fig. 7D**). A transient increase to approximately 4–5 Å occurred near 210–240 ns, after which the short-distance interaction was restored. F438 provided a persistent hydrophobic anchor, maintaining a side-chain-to-aromatic distance of approximately 3.5–4.0 Å throughout the simulation. Additional aromatic contacts involving Y228 and F442 were present in all six sampled structures, while Y230 and W346 were retained in five. The principal local rearrangement involved N439. Before approximately 190 ns, the N439–cyano distance was generally 5–7 Å. It subsequently decreased to approximately 3.0–3.5 Å and remained shorter during the later trajectory. This transition coincided with the temporary weakening and subsequent recovery of the R466 interaction, indicating local optimization of the existing pose rather than relocation to a separate binding region. Febuxostat therefore adopted a polar–aromatic co-anchored recognition mode, in which R466 engagement and persistent F438-centered hydrophobic packing supported stable cavity occupation, while N439 provided an additional late-stage polar contact.

Dotinurad underwent the largest positional change relative to the 250-ns reference structure, but the trajectory did not indicate unrestricted mobility or migration into a different cavity (**Fig. 7B**). Instead, the ligand reorganized within the same recognition site while retaining several core contacts (**Fig. 7C**). K382 remained approximately 2.5–2.8 Å from the hydroxyl-bearing region of dotinurad throughout the simulation, indicating a persistent polar anchor. F438 also remained associated with the aromatic scaffold, with distances predominantly within approximately 3.8–4.8 Å (**Fig. 7D**). Y230 and F438 contacted dotinurad in all six late-stage structures, while N35 contributed a less frequent polar contact. The principal conformational change involved the chlorinated aromatic end. The D378–chlorine distance was generally 5–8 Å during the earlier trajectory and shortened to approximately 3–4 Å after the major reorientation. This change occurred without loss of the K382 and F438 contacts, indicating that dotinurad reorganized around a retained polar–aromatic framework. The D378–chlorine geometry did not satisfy the directional criteria required for assignment of a halogen bond. Dotinurad therefore adopted an adaptive same-pocket recognition mode. Its broader conformational ensemble reflected reorientation around a conserved K382–F438–Y230 framework rather than loss of cavity association. Compared with its more compact recognition in URAT1, the larger rearrangement required in OAT1 is consistent with less exact geometric complementarity between dotinurad and the OAT1 cavity.

Ruzinurad exhibited a second form of adaptive recognition. Its mean late-stage RMSD was 2.20 Å, and the full trajectory revealed a pronounced redistribution of its polar interactions (**Fig. 7B**). During the initial approximately 160–170 ns, the ruzinurad carboxylate remained close to K382, with a minimum nitrogen–oxygen distance of approximately 2.5–3.5 Å, while R466 was located approximately 10–13 Å away. After the conformational transition, the K382–carboxylate distance increased to approximately 10–13 Å, whereas the R466–carboxylate distance decreased to approximately 2.5–3.0 Å (**Fig. 7C, D**). This reciprocal behavior defines a clear K382-to-R466 polar-anchor switch. The distal aromatic group changed concurrently. The Y230–quinoline distance was initially approximately 3.5–4.0 Å, increased to approximately 8–10 Å during the transition, and subsequently returned to approximately 4–5 Å over much of the later trajectory. Within the 250–500 ns interval, Y230 and Y354 retained aromatic contacts in all six sampled structures, while F438 was present in five. R466 contacted the carboxylate group in four of six structures. A short bromine-associated contact with R466 was also observed in four sampled structures. However, the corresponding C–Br···acceptor angle was approximately 99°, which is incompatible with a directional halogen bond. This contact should therefore be regarded as nonspecific short-range proximity rather than a stabilizing halogen interaction. Ruzinurad consequently adopted a polar-anchor-switching recognition mode. Its carboxylate group transferred from K382 to R466, while the aromatic scaffold remained partially confined by Y230, Y354, and F438. Relative to benzbromarone and febuxostat, its interaction network was less redundant, allowing continued positional adjustment within the cavity.

These MD simulations identify two mechanistically distinct classes of OAT1 recognition (**Fig. 7**). Benzbromarone and febuxostat retained persistent, multiply anchored conformations. Benzbromarone combined a D378-directed halogen-bond-compatible contact, a stable K382 polar anchor, and extensive aromatic enclosure. Febuxostat was stabilized by an R466-centered charge-assisted interaction, persistent F438 packing, and a later-forming N439 contact. Dotinurad and ruzinurad instead underwent adaptive remodeling within the same cavity. Dotinurad retained a K382–F438–Y230 framework while its chlorinated aromatic region repositioned toward D378. Ruzinurad showed a more explicit redistribution of its polar interactions, with its carboxylate anchor switching from K382 to R466.

## 4. Discussion

Effective uricosuric therapy requires not only potent suppression of urate reabsorption but also preservation of the renal and intestinal transport pathways that contribute to urate elimination and drug disposition.^47,48^ By comparing four chemically distinct urate-lowering agents across URAT1, ABCG2, and OAT1 within a common structural and molecular dynamics framework, this study links their divergent transporter profiles to dynamic interaction topology—the spatial organization of ligand contacts and their persistence or redistribution within each cavity (**Fig. 8**).

**Figure 8.**
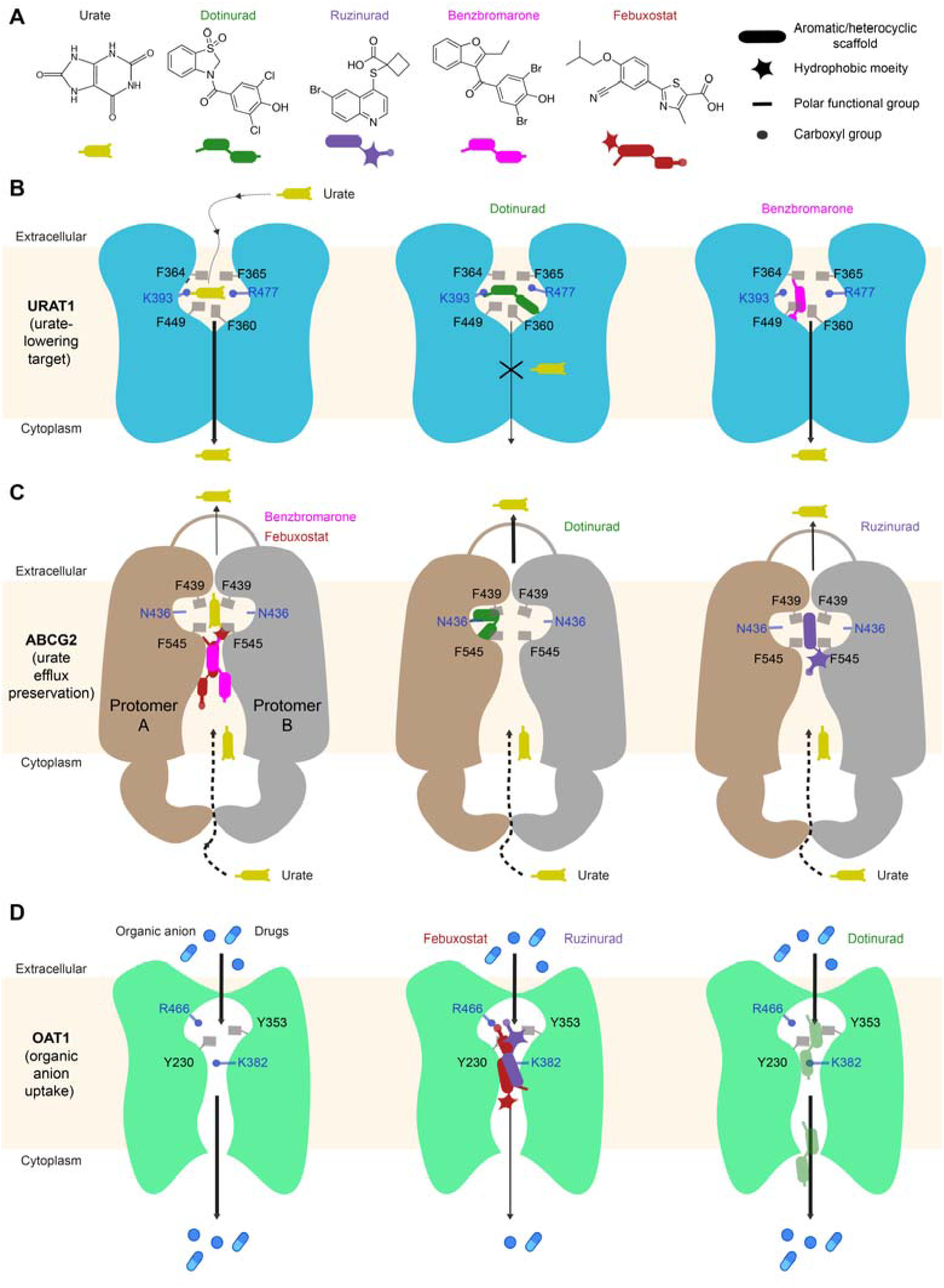
Schematic summary of transporter-dependent recognition of urate-lowering agents. **(A)** Schematic representations of urate, dotinurad, ruzinurad, benzbromarone, and febuxostat. Rounded bars, stars, short lines, and small circles represent aromatic/heterocyclic scaffolds, hydrophobic moieties, polar functional groups, and carboxyl groups, respectively. Ligand cartoons are colored yellow for urate, green for dotinurad, purple for ruzinurad, magenta for benzbromarone, and red for febuxostat. **(B)** URAT1-mediated urate uptake and representative ligand-recognition modes within the substrate-binding cavity. F360, F364, F365, and F449 form the depicted aromatic environment, with K393 and R477 contributing to polar recognition. Dotinurad establishes a compact, distributed interaction network overlapping the urate-recognition region, whereas benzbromarone illustrates offset or extended cavity occupancy with partial substrate-site overlap. The cross denotes interference with urate uptake. **(C)** ABCG2-mediated urate efflux and distinct recognition patterns within the homodimeric central cavity. Protomers A and B are shown in brown and gray, respectively, with selected cavity residues F439, F545, and N436 labeled. Benzbromarone and febuxostat maintain persistent interprotomer engagement, whereas dotinurad exhibits localized, asymmetric recognition. Ruzinurad favors junction-centered aromatic confinement with dynamically exchangeable contacts. Together, these patterns illustrate ligand-dependent differences in the spatial organization and persistence of contacts within the ABCG2 cavity. **(D)** OAT1-mediated uptake of organic anions and drug substrates, illustrating the relevance of off-target recognition to drug disposition. Blue circles and capsules represent organic anions and drug substrates, respectively. Selected pocket residues Y230, Y353, K382, and R466 are labeled. Febuxostat engages an R466-centered carboxylate anchor, whereas ruzinurad redistributes its carboxylate interaction between K382 and R466. Dotinurad exhibits greater conformational mobility within the OAT1 cavity, consistent with the absence of persistent salt-bridge anchoring. These recognition modes provide structural context for potential interference with OAT1-mediated substrate uptake and drug disposition.

A central observation of this study is that these recognition patterns can be organized along three related dimensions: spatial connectivity, temporal persistence, and interaction multiplicity or chemical redundancy. These terms are used here as operational descriptors rather than as independent thermodynamic variables. Spatial connectivity describes whether stabilizing interactions remain localized to one region or connect chemically distinct regions of a ligand, pocket, or—in ABCG2—two protomers. Temporal persistence captures whether the principal contacts are maintained within the conformational ensemble or repeatedly exchanged during remodeling, a temporal dimension relevant to drug–target residence time and kinetic selectivity^49,50^. Interaction multiplicity reflects whether recognition depends predominantly on a single anchor or is distributed among several partially compensatory aromatic, polar, electrostatic, or directional interactions.^51^ This formulation has precedent in structure-based pharmacology: protein–ligand interaction fingerprints encode multidimensional contact patterns and have been applied to polypharmacology and selectivity analysis; transporter-focused molecular modeling provides a framework for examining drug–transporter interactions;^52^ and dynamic pharmacophore approaches have incorporated MD-derived interaction occurrence.^53–55^ These precedents support the use of connectivity, persistence, and multiplicity as a comparative description for the present transporter data, while emphasizing that MD contact persistence is not equivalent to experimentally measured residence time.

Within this framework, URAT1 emerges as the transporter in which dotinurad achieves the most complete topological match (**Fig. 8B**). Recent cryo-EM studies of URAT1 have established a phenylalanine-rich central cavity in which urate and uricosuric inhibitors engage polar residues coupled to the antiport cycle, and several high-potency inhibitors stabilize inward-facing or transport-incompetent states. Across independent structural studies, dotinurad, benzbromarone, lesinurad, verinurad, and other chemotypes were shown to exploit overlapping but chemically distinct combinations of aromatic enclosure and polar gating residues.^19,21,22,27^ Dotinurad maintained the most compact ensemble and distributed its stabilization between the phenylalanine-rich aromatic region and polar interactions at the opposite end of the molecule, constraining both translation and rotation (**Fig. 8B**). Ruzinurad reached a similarly persistent URAT1 state through a different pattern dominated by the R477-centered ionic anchor and aromatic enclosure. Benzbromarone retained a stable hydrophobic core while allowing greater peripheral rearrangement (**Fig. 8B**). Thus, potent URAT1 inhibition does not correspond to a single recognition mode; rather, different chemotypes can achieve high on-target compatibility through distinct on-target topologies, provided that the resulting network is sufficiently complete and persistent within the URAT1 cavity. In that sense, dotinurad is not merely a potent binder, but a ligand whose geometry and chemistry are unusually well matched to the interaction architecture of URAT1, contributing to its selectivity over other renal organic-anion transporters.^56^

ABCG2 offers an informative comparison because its twofold-symmetric central cavity accommodates chemically diverse substrates and inhibitors (**Fig. 8C**). Functional and structural studies identify F439 as a key aromatic determinant of ligand recognition, with inhibitors generally forming more extensive cavity contacts than transported substrates^57^. Cryo-EM analysis of Ko143 derivatives further shows that binding depth alone does not determine inhibitory potency: the less potent derivative MZ82 occupies a deeper position in the central cavity yet stabilizes a conformation resembling an early substrate-associated transport state^24^. These findings highlight the importance of how ligand contacts are organized within the cavity. Within this shared recognition environment, our simulations reveal distinct modes of ligand stabilization (**Fig. 8C**). Benzbromarone formed a comparatively constrained F439-centered interprotomer state, reinforced by a potential bromine-associated directional contact with N436. Febuxostat maintained extensive aromatic and hydrophobic contacts across the two protomers in two orientation-reversed configurations, indicating that persistent interprotomer engagement can accommodate substantial orientational variability. Dotinurad maintained cavity occupancy through localized, asymmetric recognition, with contacts contributed by both protomers redistributed as the ligand reoriented. Ruzinurad likewise remained confined near the protomer junction through bilateral aromatic interactions, accompanied by dynamically exchangeable polar contacts. Together, these MD observations suggest that sustained cavity association can coexist with reorganization of individual contacts. They further indicate that the spatial organization and persistence of the resulting interaction networks may help account for differences in ABCG2 inhibition. In particular, the localized, adaptable recognition of dotinurad provides a structural rationale for its limited interference with ABCG2-mediated urate efflux, consistent with its reported selectivity for URAT1^5,6^.

The OAT1 results place these differences in the context of SLC22-family secretory transporters (**Fig. 8D**). High-resolution OAT1 structures have shown that chemically diverse organic anions are accommodated within a conserved aromatic cage, providing a structural basis for the broad substrate repertoire of this transporter.^25^ Recent human OAT1 structures further indicate that inhibitor recognition can involve not only occupation of the central site but also restriction of substrate entry or exit, thereby increasing inhibitor retention.^26^ In our simulations, benzbromarone and febuxostat more readily exploited this polyspecific architecture by maintaining persistent, multiply anchored OAT1 states in which polar or ionic contacts were combined with extensive aromatic enclosure (**Fig. 8D**). Dotinurad and ruzinurad, in contrast, required substantial redistribution of their contacts: dotinurad reorganized around a retained polar–aromatic framework without persistent salt-bridge anchoring (**Fig. 8D**), whereas ruzinurad transferred its dominant carboxylate anchor between alternative charged environments. Together, these results suggest that carboxylate-mediated ionic anchoring in febuxostat and ruzinurad, and coordinated polar–aromatic stabilization in benzbromarone, favor more strongly anchored OAT1 recognition than the adaptive accommodation of dotinurad. These differences may contribute to varying degrees of interference with OAT1-mediated organic anion uptake and renal drug secretion, with the absence of persistent salt-bridge anchoring in dotinurad providing a structural rationale for its reported limited transporter inhibition^58^.

These comparative results also suggest practical principles for drug discovery. Rather than optimizing a candidate solely against a URAT1 docking score or a single static pose, the same compound can be represented by a dynamic interaction-topology fingerprint across the intended and off-target transporters. A useful fingerprint could include spatial connectivity, contact persistence, directional anchoring, interaction multiplicity or redundancy, and conformational preorganization. These descriptors should not be interpreted as a surrogate affinity or potency scale; rather, they summarize complementary features of the interaction ensemble. Similar concepts have been used in interaction-fingerprint analyses, transporter dynamic pharmacophore studies, and recent large-scale MD-based contact-persistence workflows, where persistent functional-group contacts were used to prioritize poses and identify ligand moieties for optimization.^51,53,59^ For an ideal selective uricosuric, the desired profile would not simply be “high interaction” at URAT1 and “low interaction” elsewhere, but a connected and persistent on-target network in URAT1 coupled to less complete, more adaptive, or less directionally anchored networks in ABCG2 and OAT1. This differential topology window may offer a more informative medicinal-chemistry objective than maximizing on-target potency in isolation.

Several limitations should nevertheless be acknowledged. First, the present study relies on a combination of experimental structures and structure-guided models. Second, although all-atom MD simulations provide information on pose compatibility, contact persistence, and adaptive remodeling, they do not directly measure binding free energy or transport inhibition and cannot capture the full transport cycle on the timescales examined. Third, the relationship between the simulated interaction patterns and reported pharmacology is strongest at the level of qualitative concordance rather than formal quantitative prediction. Finally, not all residues implicated by the simulations have yet been subjected to systematic mutational validation in the off-target transporters. These caveats do not alter the main conclusions, but they define the appropriate scope of interpretation. Future work should combine targeted mutagenesis, transporter activity assays, and—where feasible—experimental structures of additional drug–transporter complexes to test the causal importance of the topological features proposed here.

## 5. Conclusion

In summary, systematic comparison of dotinurad, benzbromarone, febuxostat, and ruzinurad across URAT1, ABCG2 and OAT1 links their divergent transporter profiles to the spatial organization and persistence of ligand contacts. Dotinurad therefore illustrates a favorable differential interaction topology: a compact and persistent, substrate-overlapping recognition network in URAT1 coupled to localized or adaptive accommodation in ABCG2 and OAT1. This pattern is concordant with its pharmacological profile of potent URAT1 inhibition, substantially weaker activity against ABCG2 and OAT1, and clinically effective urate lowering. Ruzinurad employs charge-assisted anchoring in URAT1, junction-centered aromatic confinement with exchangeable contacts in ABCG2, and switching between alternative carboxylate anchors in OAT1. Benzbromarone and febuxostat more readily sustain persistent multipoint engagement in ABCG2 and OAT1. Together, these findings support dynamic interaction topology as a structural correlate of transporter selectivity and provide a framework for prioritizing uricosuric agents that sustain URAT1 recognition while minimizing interference with transporters involved in urate elimination and drug disposition.

## CRediT authorship contribution statement

**Yu Jiang:** Conceptualization, Methodology, Formal Analysis, Writing-Original Draft, Investigation. **Wenzhuo Li:** Conceptualization, Data Processing, Writing-Review & Editing, Validation. **Danming Liu:** Software, Validation, Writing-Review & Editing, Table/Figure Preparation. **Xiaoqian Jing:** Writing – Review & Editing, Literature Review. **Sijin Wu:** Methodology, Writing – Review & Editing. **Dehua Yang:** Supervision, Writing – Review & Editing, Funding Acquisition

## Acknowledgments

This work was partially supported by the CAS Strategic Priority Research Program (XDB1060402 to D.H.Y.); National Science and Technology Major Project of China (2025ZD1802003 to D.H.Y.); the Lingang Laboratory, Grant No. LGL-2612-05 (D.H.Y.); the Explorer Program of Science and Technology Commission of Shanghai Municipality (25TS1400700 to D.H.Y and Q.T.Z); Shanghai Oriental Talents Program (D.H.Y.); State Key Laboratory of Chemical Biology (SKLCB-2025-01 to D.H.Y.).

## Data availability

Data will be made available on request.

